# A standardized anatomical atlas of human brain ultrasound

**DOI:** 10.64898/2026.12.07.770001

**Authors:** Siyar Bahadir, Raphael Bertani, Marcio Yuri Ferreira, Leonardo Januário Campos Cardoso, Griffin Thomas, Netanel Ben-Shalom

## Abstract

Intraoperative brain ultrasound samples a limited field that varies with surgical exposure and probe orientation. We aligned pre-resection B-mode ultrasound and paired MRI from 89 ReMIND subjects in Montreal Neurological Institute space, then constructed a population atlas by averaging ultrasound only where acquisitions provided coverage. We compared MRI-derived anatomical compartments and quantified landmark coverage across six regional views. Median ipsilateral caudate coverage was 91.5–100% in frontal views, and median ambient cistern coverage was 98.3–98.7% in perisylvian views. Median B-mode intensity was higher in the suprasellar and interpeduncular cisterns than in the prepontine cistern. The atlas relates view-specific sampling and B-mode appearance to corresponding MRI anatomy, and a virtual probe provides additional matched sections for exploring surgical views.

## Introduction

Intraoperative ultrasound gives the surgeon an updated view of the brain during tumour surgery. Changes in brain shape and position can weaken the correspondence between the operative field and the preoperative MRI used for navigation.^1,2^ B-mode ultrasound can be repeated during the operation, and a randomized trial and meta-analysis support its use as an adjunct to glioma resection.^3,4,5^ To use an image for orientation, the surgeon has to recognize a relationship that matters for the next step of the operation. The ventricle and its choroid plexus, the falx, and characteristic sulci can anchor that interpretation. Their appearance in a given sweep depends on the exposure, the direction of insonation and the section through the brain.^2,3,6,7^

Surgical guides describe landmarks to look for from common exposures and show how to obtain useful views.^3,6,7^ Paired imaging collections have opened a complementary line of research. BITE, RESECT and ReMIND made intraoperative ultrasound and MRI available for comparison within subjects.^8,9,10,11^ ReMIND2Reg has used ReMIND to benchmark MRI–ultrasound registration, including the recovery of anatomical correspondence after brain shift.^11,12,13,14^ ReMIND has also been used to assess ultrasound rendered from MRI and, in a preprint, to benchmark the reverse task of synthesizing MRI from ultrasound.^15,16^ Together, these studies have made cross-modal correspondence and image synthesis questions that can be evaluated on shared data.

Pairing MRI with ultrasound establishes where an individual ultrasound acquisition lies in the brain, but a population reference poses a different problem. A structural brain MRI typically covers the whole brain.

Each intraoperative ultrasound acquisition samples a limited volume determined by the surgical exposure and the position and orientation of the probe.^2,3,6,8^ Its field may overlap with one acquisition and complement another, and the same structure can appear different when insonated from different directions. It therefore remains an open question whether such partial and heterogeneous observations can be assembled into a single anatomical reference. Such a reference would need to retain the spatial relationships between structures and show which parts of the brain the ultrasound acquisitions sampled. For a surgeon, that information distinguishes a landmark outside the acquired field from one that lies within the field but is difficult to recognize.

Population reference spaces offer a way to address this problem. The Montreal Neurological Institute (MNI) and International Consortium for Brain Mapping templates gave investigators shared coordinates in which to compare the location of an observation across subjects.^17,18,19^ BigBrain extended that principle to histological anatomy, placing features observed with a different technique in the same reference frame.^20^ A related approach in surgical anatomy used shared landmarks to compare vagal branch locations across donors and identify candidate stimulation sites.^21^ For intraoperative ultrasound, BITE established an early precedent by expressing paired MRI and ultrasound in a Talairach-like orientation and position, with native scale preserved.^9,22^ The paired acquisitions in ReMIND make it possible to extend this approach. Their alignment to the corresponding MRI provides a route for placing ultrasound volumes acquired from different exposures and angles into the same standard space. The MRI can then serve as an anatomical reference for evaluating the pooled ultrasound image, and the standard coordinates allow comparison with independently derived anatomical and functional maps.^8,11,19,23,24^

We hypothesized that intraoperative B-mode ultrasound volumes acquired from different surgical exposures and probe angles provide sufficient complementary coverage to construct a single anatomically coherent population mean in MNI space. To test this, we used paired MRI and ultrasound from 89 ReMIND subjects to map the ultrasound volumes into MNI space. We used AssemblyNet^25,26^ to segment brain anatomy on MRI and the Cerebromap cistern segmentation model to delineate the cisterns. We averaged ultrasound intensity at each location using only scans that covered it and assessed its anatomical correspondence against the mean MRI and MRI-derived segmentations. We then used the atlas to determine which anatomical relationships each of six regional views sampled. Our aim was to provide a reference that surgeons could use to choose and interpret views and that researchers could use to relate intraoperative ultrasound to other measurements of the human brain. The population mean and view-specific analyses show how complementary acquisitions can be used to compare the appearance and sampling of brain structures in one anatomical space.

## Results

### Cerebral Echo Atlas

We developed [Cerebral Echo Atlas](https://remind.cerebromap.me/), an interactive sonographic atlas in Montreal Neurological Institute (MNI) space, using paired pre-resection B-mode ultrasound and MRI from 89 ReMIND subjects. Users can explore the whole-cohort mean, the left- or right-sided mean, or an individual case. They can view the ultrasound and corresponding MRI separately or blend them, and display structures such as the insula, thalamus, lateral ventricles and basal cisterns as slice overlays or 3D models. The virtual probe allows users to generate synthetic MRI views by reslicing the registered MRI at a chosen position and orientation and to inspect the corresponding B-mode ultrasound section. Users can reproduce the coronal perisylvian, sagittal frontal and axial perirolandic views shown in Fig. 5 or adjust the probe to examine how the visibility and appearance of anatomical landmarks change across imaging planes. We believe this atlas will be an important resource for surgeons interpreting intraoperative ultrasound and for device designers evaluating how probe geometry and orientation affect anatomical coverage.

### Cohort mean images, anatomical segmentations and tissue-specific B-mode intensity

Eighty-nine subjects contributed one acquisition each to the mean B-mode, T1-weighted MRI and anatomical segmentation maps on a common 1 mm Montreal Neurological Institute (MNI) grid (Fig. 1A–E and Supplementary Fig. 3B). The three-dimensional surfaces derived from the mean MRI segmentations show the cortical regions, ventricles, cisterns, deep gray nuclei, brainstem, and cerebral and cerebellar white matter (Fig. 1A,B). Matched sagittal, axial and coronal sections placed the same tissue boundaries, CSF compartments and individual gray matter regions on the mean MRI and B-mode images (Fig. 1C–E). The number of scans sampling a location varied across the atlas. Maps of the number of ultrasound acquisitions covering each voxel show that more scans overlapped near the centre of the combined field than near its margins (Supplementary Fig. 4A).

**Figure 1.**
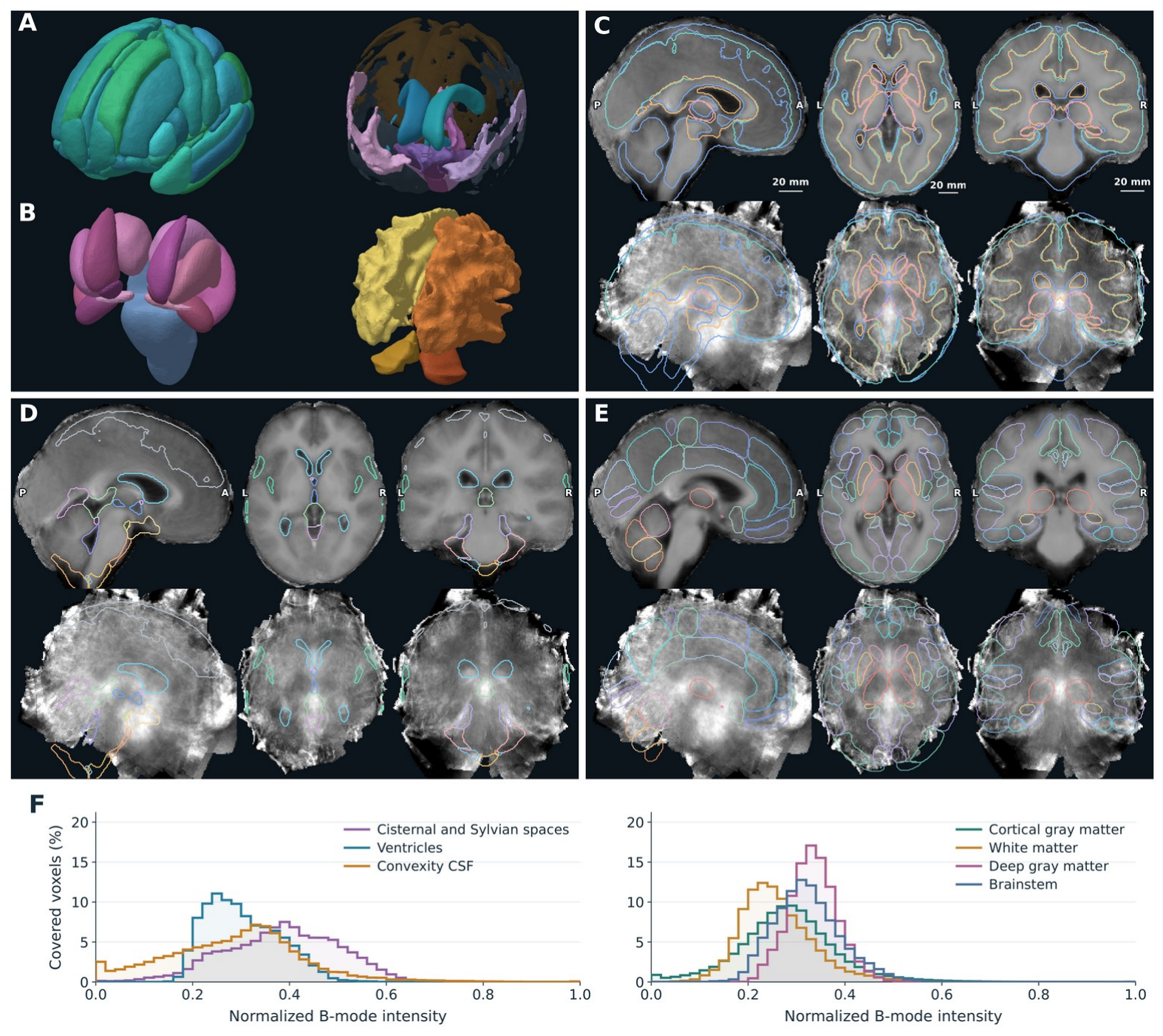
Cohort anatomy and B-mode ultrasound intensity. **A, B**. Mean 3D segmentations from 89 ReMIND subjects show the cerebral cortex and cerebrospinal fluid (CSF) spaces (A), and deep gray matter, brainstem, and white matter (B). **C–E**. Matched mean MRI (top) and B-mode ultrasound (bottom) show broad tissue classes (C), fluid compartments (D), and gray matter regions (E). In C, gold denotes white matter, turquoise cortical gray matter, blue CSF, and pink deep gray matter. **F**. Median normalized B-mode intensity was higher in the cisterns and Sylvian fissures (0.389) than in the ventricles (0.292) or convexity CSF (0.298). Deep gray matter had a higher median than cerebral white matter (0.334 vs. 0.250).

The cisterns and Sylvian fissures had the highest median normalized B-mode intensity among the three fluid groups (0.389), followed by frontoparietal convexity CSF (0.298) and the ventricular system with its connecting channels (0.292) (Fig. 1F). Deep gray matter had the highest median among the sampled tissue groups (0.334), followed by brainstem (0.318), cortical gray matter (0.281) and cerebral white matter (0.250) (Fig. 1F).

### Coverage of anatomical landmarks and white matter tracts across six views

Among the 86 acquisitions with the probe positioned to the left or right of the midline, 29 were frontal (14 left, 15 right), 37 were perisylvian (19 left, 18 right) and 20 were perirolandic (12 left, 8 right) (Fig. 2A,B,D). The remaining three acquisitions had midline entry and contributed to the whole-cohort means (Fig. 1C–F and Fig. 2A,B). Individual probe locations and directions of insonation varied within each of the six views (Fig. 2A,B).

**Figure 2.**
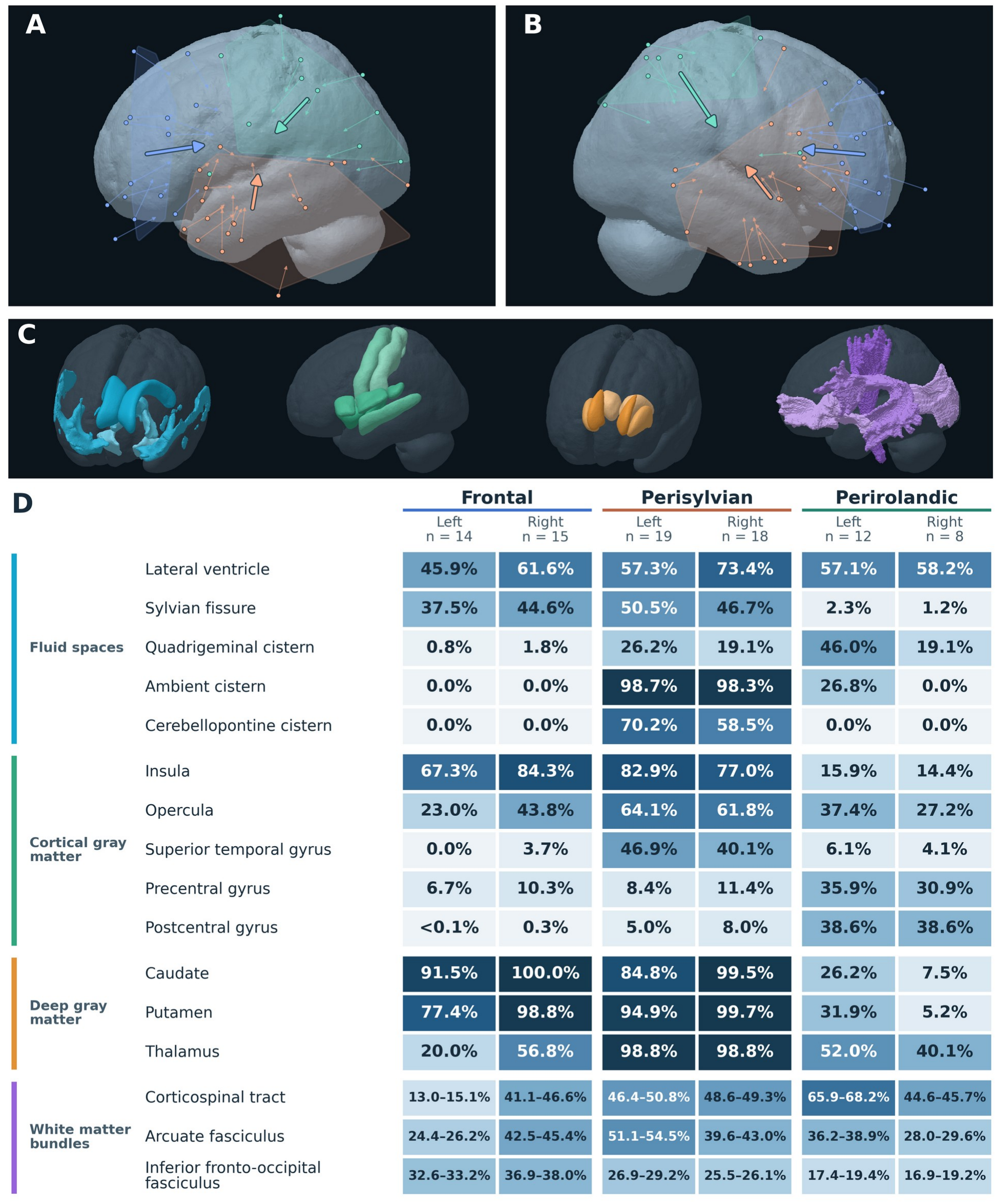
Probe geometry and anatomical coverage across six ultrasound views. **A, B**. Probe locations and directions of insonation for left-sided (A) and right-sided (B) acquisitions. Bold arrows mark mean directions. Blue, orange, and teal indicate frontal, perisylvian, and perirolandic views. **C, D**. C shows the anatomical structures. D reports median coverage across subjects in each view. Coverage is the percentage of a structure’s volume inside the ultrasound field. Median caudate coverage was 91.5–100% in frontal views. Median ambient cistern coverage was 98.3– 98.7% in perisylvian views. The perirolandic views had the highest median postcentral coverage (38.6% for both sides).

The median proportion of the ipsilateral lateral ventricle within the acquired field ranged from 45.9% to 73.4% across the six views (Fig. 2C,D). Both perisylvian views covered a median of at least 98% of the ipsilateral ambient cistern and thalamus, while median cerebellopontine cistern coverage was 70.2% on the left and 58.5% on the right (Fig. 2D). Both perirolandic views had the highest median precentral and postcentral gyrus coverage on their respective sides, with values of 30.9–38.6% for these gyri (Fig. 2D).

Across the three alternative mappings of the reference tracts into MNI space, median coverage of the volume enclosing the reference corticospinal tract was 65.9–68.2% in the left perirolandic view and 44.6–45.7% in the right perirolandic view (Fig. 2C,D). For each view, voxelwise scan counts show where the acquisitions used to calculate the regional mean overlap (Fig. 4C–E and Supplementary Fig. 4B–D).

### B-mode intensity across ventricles, cisterns and fissures

The ventricular atlas showed the bilateral main lateral ventricular components and inferior horns, third ventricle and fourth ventricle in three dimensions and on matched MRI and B-mode sections (Fig. 3A,D). The third ventricle had a higher median B-mode intensity (0.423) than either main lateral ventricular component (0.279 left and 0.289 right) or either inferior horn (0.330 left and 0.333 right) (Fig. 3G).

**Figure 3.**
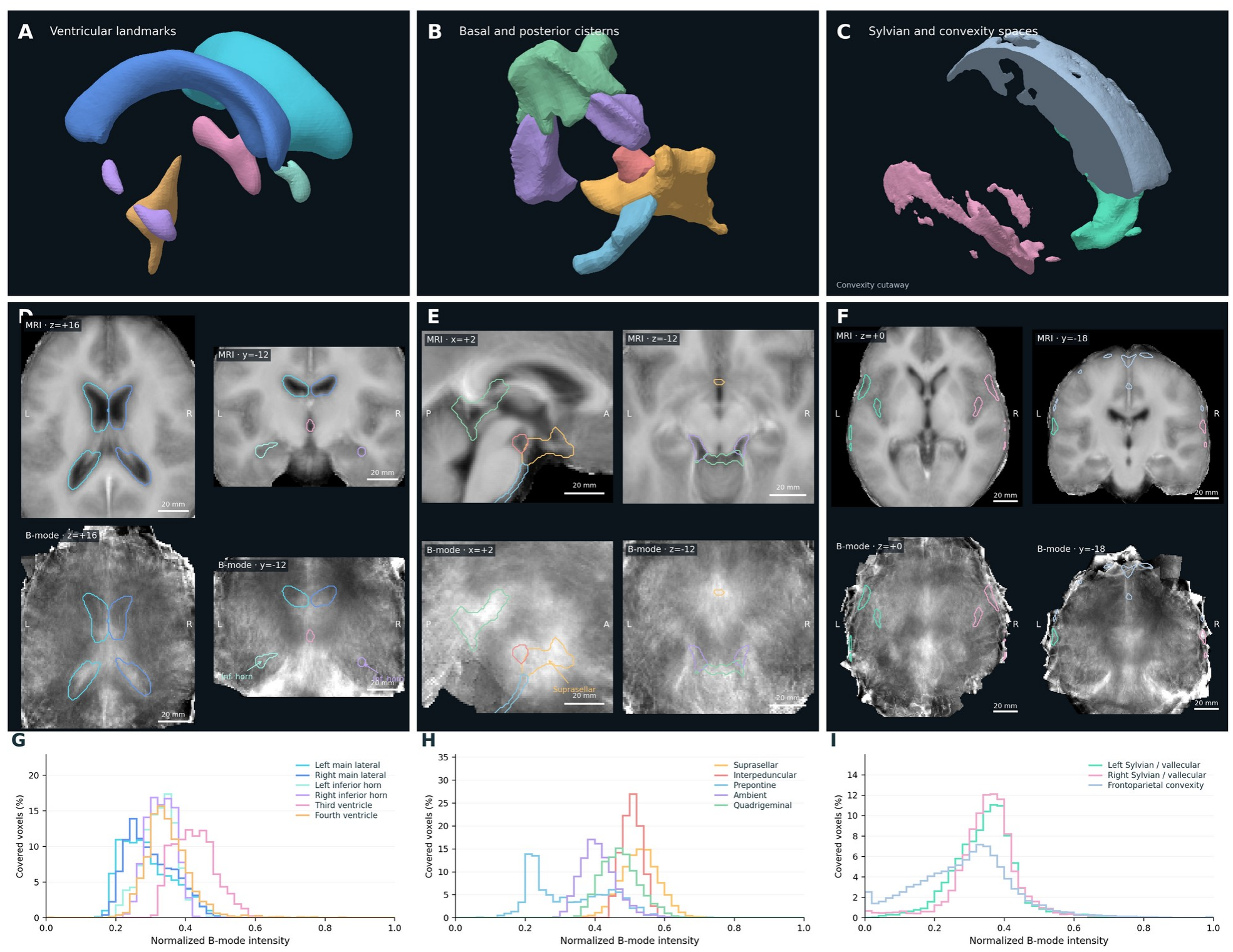
Fluid compartments in the ReMIND cohort atlas. **A–C**. Mean 3D segmentations show the ventricles (A), basal and posterior cisterns (B), and Sylvian and convexity CSF spaces (C). **D–F**. The same compartments are outlined on mean MRI (top) and B-mode ultrasound (bottom). **G–I**. The B-mode intensity distributions differ across compartments. The third ventricle (G) and interpeduncular cistern (H) show a shift toward higher intensities compared with the main lateral ventricles and prepontine cistern, respectively. Intensity distributions in the left and right Sylvian fissures overlap (I).

The coronal, sagittal and axial comparisons identified the locations of the cisternal and Sylvian outlines relative to signal in the mean B-mode volume (Fig. 3B,C,E,F). Among the five basal and posterior cisterns shown, the suprasellar (0.530) and interpeduncular (0.506) cisterns had the highest median intensities, and the prepontine cistern had the lowest (0.311) (Fig. 3H). The left and right Sylvian fissure distributions overlapped, with median intensities of 0.351 and 0.356, respectively, and frontoparietal convexity CSF showed a broader distribution extending to lower intensities (median 0.298) (Fig. 3I).

### Anatomical landmarks in matched regional MRI and ultrasound sections

The probe locations and corresponding MRI and ultrasound sections show how the landmarks are arranged when imaged from each side (Fig. 4A–E).

**Figure 4.**
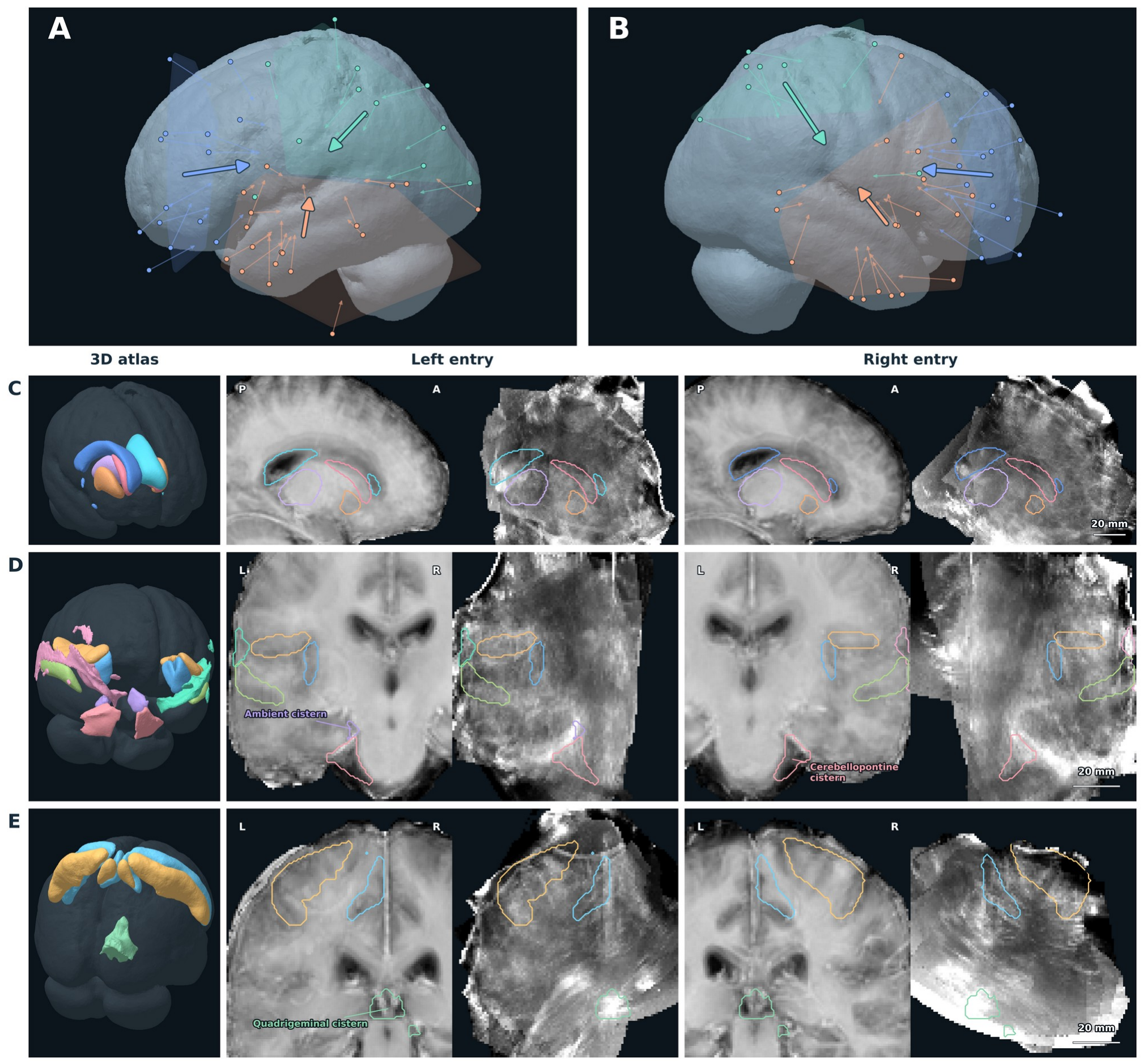
Anatomical landmarks in the six regional ultrasound views. **A, B**. Probe locations and directions of insonation for left- and right-sided acquisitions. **C–E**. Bilateral 3D anatomy and matched mean MRI and B-mode images show landmarks for each entry side. **C**. Frontal views show the lateral ventricle (cyan or blue), caudate (pink), putamen (orange), and thalamus (violet). **D**. Perisylvian views show the Sylvian fissure, insula, opercula, superior temporal gyrus, and cerebellopontine cistern. The section for the left-sided view also shows the ambient cistern. **E**. Perirolandic views show the precentral (cyan) and postcentral (gold) gyri and the quadrigeminal cistern (green).

### Lateral ventricle and deep gray nuclei in frontal views

The frontal parasagittal sections located the lateral ventricle relative to the caudate, putamen and thalamus on each side (Fig. 4C). Median caudate coverage was 91.5% on the left and 100.0% on the right, while median putamen coverage was 77.4% and 98.8%, respectively (Fig. 2D and Fig. 4C).

### Sylvian fissure, insula and cisterns in perisylvian views

The perisylvian coronal sections placed the Sylvian fissure between its cortical landmarks, including the insula, opercula and superior temporal gyrus (Fig. 4D). The cerebellopontine cistern intersected both displayed fields, and the ambient cistern appeared in the section for the left-sided view (Fig. 4D). In three dimensions, median coverage of the ipsilateral insula was 82.9% on the left and 77.0% on the right (Fig. 2D and Fig. 4D).

### Central gyri and quadrigeminal cistern in perirolandic views

The perirolandic coronal sections located the precentral and postcentral gyri and extended medially to the quadrigeminal cistern (Fig. 4E). Median postcentral gyrus coverage was 38.6% on both sides, and median quadrigeminal cistern coverage was 46.0% in the left-entry group and 19.1% in the right-entry group (Fig. 2D and Fig. 4E).

### Virtual probe trajectories and matched MRI and ultrasound sections

The three-dimensional views show the virtual probe and its fan-shaped B-mode section in relation to the fluid spaces and deep nuclei that the section intersects (Fig. 5A1–A3). The same mean atlas provides matched MRI and B-mode sections at a coronal perisylvian level, a sagittal frontal level and an axial perirolandic level (Fig. 5B–D).

**Figure 5.**
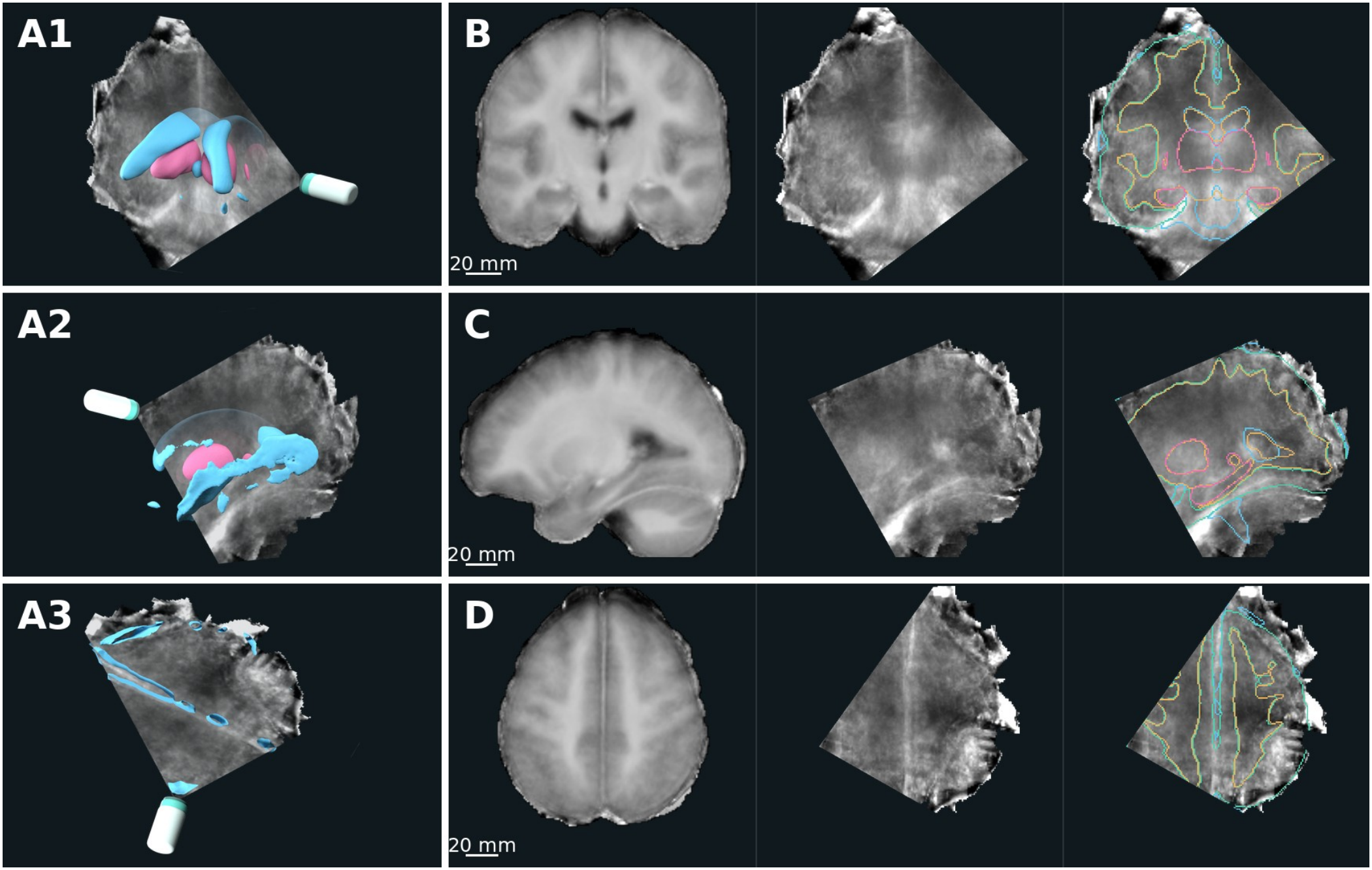
Virtual probe and matched anatomical sections. **A1–A3**. Virtual probe and B-mode fan from the corresponding coronal, sagittal and axial sections in B–D. Selected intersecting fluid spaces are blue and deep nuclei are pink. The superior axial view in A3 shows frontoparietal convexity CSF within 5 mm of the imaging plane. **B–D**. Coronal perisylvian (B), sagittal frontal (C) and axial perirolandic (D) sections. Each row shows mean T1 MRI, mean B-mode and the same B-mode image with MRI-derived contours. Teal marks cortical gray matter, gold cerebral white matter, pink deep gray matter and blue CSF.

Each row shows mean T1 MRI, mean B-mode and the same B-mode image with MRI-derived contours. Teal marks cortical gray matter, gold cerebral white matter, pink deep gray matter and blue CSF.

## Discussion

Pooling partial ultrasound acquisitions in MNI space provides an anatomical reference for choosing a view based on the structures and spatial relationships a surgeon needs to see (Figs. 1, 2 and 4). Differences in brightness among ventricles and cisterns raise questions about which local structures and acoustic effects produce the observed signal (Fig. 3). The comparison with reference white matter tracts demonstrates how an acquired ultrasound field can be related to independently derived maps and suggests an extension to functional MRI and functional ultrasound (Fig. 2C,D). The virtual probe lets learners explore the same anatomical relationships by changing where and at what angle they slice through the atlas (Fig. 5). Clinical evaluation will need to establish how consistently the coverage patterns recur across centres and how reliably readers recognize landmarks on individual scans.

The most direct use of the atlas is to start with an anatomical relationship and work back to the views that sample it. Median ipsilateral caudate coverage exceeded 90% in both frontal groups, and the matched sections show how the lateral ventricle can orient the reader to the caudate and nearby putamen. The ipsilateral thalamus was less consistently sampled from the frontal views, so the ventricle and caudate give a more dependable starting point within this cohort (Figs. 2D and 4C). That distinction is useful when consulting the atlas for a particular structure. A view can sample one member of a familiar anatomical group extensively while leaving another near the edge of the field.^3,6,7,27^

The perisylvian and perirolandic views illustrate how the same reasoning extends from surface anatomy to deeper landmarks. The Sylvian fissure relates the opercula and insula on the perisylvian sections, and the volumetric coverage shows that those views can also reach the ambient and cerebellopontine cisterns. The ambient cistern is visible in the section shown for the left-sided view even though the perisylvian groups sampled it extensively on both sides. A surgeon considering a view for a deeper target can therefore use the coverage estimates and corresponding images together. In the perirolandic views the precentral and postcentral gyri had their highest median coverage, and the quadrigeminal cistern provided a deep midline point of orientation (Figs. 2D and 4D,E). These relationships complement existing descriptions of surgical ultrasound and microsurgical cisternal anatomy.^3,6,28,29,30^

The fluid analysis shows why orientation requires more than assigning a single appearance to CSF. In the cohort mean, the suprasellar and interpeduncular cisterns were brighter than the prepontine cistern, and the third ventricle and inferior horns were brighter than the main lateral ventricular components (Figs. 1F and 3G–I). These are comparisons of normalized B-mode signal within MRI-defined compartments. At the ventricular atrium, for example, the bright appearance of the choroid plexus can be useful for orientation, while the cavity, plexus and ventricular wall can all contribute signal within or near a ventricular contour at the resolution of these scans. That is why identifying the compartment on MRI helps interpret where a bright feature lies, and why attributing the feature to a specific structure takes a finer anatomical comparison.^3,6,7,27,31,32^

The suprasellar result gives a specific way to investigate the possibility of repeated reflections. The adjacent interpeduncular cistern offers a comparison because membranes and neurovascular structures partition the space around the midbrain.^28,33^ A bright feature could come from a reflector within the compartment, a boundary included in the scan voxel, posterior enhancement, or reverberation between interfaces.^3,31,32,34^ Acquisitions through the same compartment at different angles could test whether the bright feature stays attached to a recognizable anatomical boundary or follows the insonation path. The intensity distributions give a starting point for that test and for comparing the behaviour of the two neighbouring cisterns (Fig. 3H).

The coverage analysis used a diffusion MRI atlas to define the volumes occupied by the reference corticospinal tract, arcuate fasciculus and inferior fronto-occipital fasciculus. Bringing them into the atlas allowed us to measure how much of their expected territory lay within each acquired ultrasound field (Fig. 2C,D).^35,36,37^ A neurosurgeon can use that information to relate a view to the expected course of a tract, while an investigator with subject-specific diffusion MRI could ask how tumour displacement changes that relationship. The same operation, intersecting an observed field with a map from another modality, can be applied to cortical parcellations or functional maps in compatible coordinates.^35,38^

A perirolandic acquisition illustrates the functional question. The field may include the precentral gyrus, and an independently defined motor map can then be used to ask whether it includes the particular territory associated with hand movement. Neurosynth and NeuroQuery provide literature-derived maps that can guide the choice of regions. Neurosynth Compose supports a synthesis with explicitly selected studies, and NeuroVault provides statistical images from individual studies when those images are the appropriate reference.^23,39,40,41^ The purpose of bringing one of these maps into the atlas is to quantify coverage of a stated target. Subject-specific task fMRI, stimulation sites or cortical recordings would allow the comparison to be made against a functional measurement from the same person.^42,43,44^

This provides a direction for human functional ultrasound. Human studies have already measured task-related haemodynamic responses with functional ultrasound and compared them with fMRI and electrocortical stimulation in awake surgery. Animal work has shown how a common atlas can support comparisons of responses across acquisitions.^44,45,46,47,48^ The next step would be to map new human functional ultrasound data and their acquired fields into a common space using the accompanying anatomy. Anatomical coverage would then tell us where responses can reasonably be compared across subjects and centres. A concrete test would be to ask whether functional ultrasound and fMRI place the response on the same bank of a sulcus within a subject when both modalities sample that bank. A literature-derived map can guide task and region selection, while the two measurements within the subject provide the comparison.^23,40,44^

The virtual probe lets learners inspect the anatomical relationships from different angles. Moving the virtual probe changes the section through the cohort mean, and the learner can check the B-mode image against MRI at the same coordinates. The three-dimensional views show where the fan passes through fluid spaces and deep nuclei, which helps relate an unfamiliar section to structures that extend beyond it (Fig. 5). A learner could practise choosing a view for a specific relationship and then check where it falls in the acquired field.^3,6,7^

The atlas describes geometric coverage and image appearance in a single tumour-surgery cohort. Coverage measures the portion of a labelled structure that falls within the reconstructed field. Recognizing that structure on an individual scan is a separate observation that requires reader assessment (Figs. 2D and 4). The stability of the mean also depends on how many scans contribute at each location and how anatomy and signal vary among those scans (Supplementary Fig. 4).^2,3,11^ A useful external test would compare the extent of coverage and landmark recognition across centres using the same anatomical target and an explicit record of the acquired field. This would show where the patterns generalize and where local scanning practice or case mix changes the reference.^2,8^

Partial brain ultrasound acquisitions can be combined in standard anatomical space to create a reference for comparing view-specific coverage and image appearance. Relating the acquired fields to MRI-derived anatomy makes it possible to study how regional views sample landmarks and how ultrasound intensity varies among tissue and fluid compartments. The atlas also provides a common coordinate system for future comparisons with independently derived brain maps.

## Methods

### Ethics

This study is a secondary analysis of publicly released, de-identified ReMIND imaging data. Brigham and Women’s Hospital Institutional Review Board approved the original data collection and release (protocol 2002-P-001238). Participants gave informed consent, including consent for public data sharing.^11^

### ReMIND data source and study cohort

We used the public ReMIND collection released by The Cancer Imaging Archive (dataset DOI 10.7937/3RAG-D070) and indexed by the National Cancer Institute Imaging Data Commons. The release contains preoperative MRI and reconstructed three-dimensional intraoperative ultrasound from subjects who underwent brain tumour resection.^11^ Within-subject MRI and ultrasound pairs provided an anatomical reference for each ultrasound acquisition. We used one pre-resection B-mode acquisition per subject to characterize anatomical relationships before tissue removal (Fig. 1C–F and Supplementary Fig. 3B).

We verified data import in an initial subject (ReMIND-001) by selecting the preoperative T1-weighted MRI and the pre-resection ultrasound series from the Imaging Data Commons index by subject identifier and series metadata. We retrieved the selected DICOM series by Series Instance UID with idc-index (v0.13.5) and converted them to NIfTI with SimpleITK and GDCM. We removed a singleton fourth dimension from the ultrasound image while preserving its spatial affine and inspected the native MRI and ultrasound in the supplied coordinates.

The processing cohort comprised 107 subjects. Four did not proceed beyond AssemblyNet processing, leaving 103 for anatomical quality control. Visual review excluded 14, leaving 89 for whole-cohort analyses. The 86 acquisitions with left- or right-sided probe positions contributed to the six view-specific analyses (Fig. 2D and Supplementary Fig. 3B).

### MRI segmentation and ultrasound transformation to MNI space

We processed each subject’s preoperative T1-weighted MRI with AssemblyNet to obtain a spatially normalized MRI, tissue and regional labels, and the affine from native MRI to MNI space.^25,26^ We composed the stored ultrasound-to-native-MRI alignment with the MRI-to-MNI affine and used the composite transform to resample reconstructed B-mode intensity by linear interpolation on the same grid as the normalized MRI and its labels. We resampled the binary ultrasound acquisition mask with nearest-neighbour interpolation. The common right–anterior–superior grid contained 181 × 217 × 181 isotropic 1 mm voxels and had an origin of (−90, −126, −72) mm (Fig. 1C–E and Supplementary Figs. 1A,B and 3C).^18,19,25^

### Quality control using regional position and volume

For each of 132 AssemblyNet regions defined by the Neuromorphometrics protocol, anatomical quality control compared the three MNI centroid coordinates and log-transformed mask volume with the corresponding reference medians (Supplementary Fig. 3A,B).^25,26^ Each standardized deviation was the absolute offset from the reference median divided by 1.4826 times the median absolute deviation, with a minimum denominator of 2 mm per centroid axis and 0.10 for log volume (Supplementary Fig. 3A). The position score was the root mean square of the three standardized centroid offsets, and the volume score was the standardized log-volume deviation (Supplementary Fig. 3A). In the worked example, either score above 3.5 flags the region once (Supplementary Fig. 3A). The review used the recorded anatomical ranking by flagged-region count, with ties ordered by the mean combined score after capping scores at 10 (Supplementary Fig. 3B).

Visual review excluded ranks 1–14, through ReMIND-028, and retained the remaining 89 subjects (Supplementary Fig. 3B). The last excluded and first retained subjects each had nine flagged regions and differed in the mean combined score (Supplementary Fig. 3B). We show coronal MRI and ultrasound images with anatomical outlines from three excluded subjects at ranks 1, 6 and 14 to illustrate the range of flagged-region counts among the exclusions and the position of the review cutoff (Supplementary Fig. 3B,C).

### Voxelwise averaging of MRI and B-mode ultrasound and mapping of ultrasound sampling

We scaled MRI and B-mode intensities separately for each subject by mapping the recorded lower and upper percentile bounds to 0 and 1 and clipping values outside that interval (Fig. 1C–F and Supplementary Fig. 1A,B). To estimate the acquired ultrasound field, we retained the largest connected component of positive-intensity voxels in the source ultrasound, filled enclosed holes and resampled the resulting binary mask to the MNI grid using nearest-neighbor interpolation (Fig. 2D and Supplementary Figs. 1B and 4A). At each MNI voxel, we summed the normalized intensities within the relevant masks and divided by the number of contributing subjects, using the MRI brain mask for T1-weighted MRI and the acquired field for B-mode (Fig. 1C–E and Supplementary Fig. 1A,B). We calculated the whole-cohort means from the 89 retained subjects and applied the same rule separately within each acquisition view for the regional means (Fig. 1C–E and Fig. 4C–E). The 9 × 9 worked example uses the same axial patch near the left ventricular atrium in three subjects and shows every second voxel in plane on a 0–255 display scale (Supplementary Fig. 1A,B).

For each voxel, we counted the subjects whose acquired ultrasound fields contained that voxel and displayed counts over the corresponding cohort or view-specific mean MRI (Supplementary Fig. 4A–D). We computed the sample standard deviation of normalized B-mode intensity among contributing subjects, using the number of ultrasound acquisitions covering each voxel minus one as the denominator, and displayed it where at least five acquisitions overlapped (Supplementary Fig. 4A).

## Mean anatomy and fluid-space reconstruction

We constructed the anatomical atlas from subject-level AssemblyNet tissue and structure masks and the MRI-derived segmentation of CSF spaces, which labels cisterns, fissures and modeled ventricular connections (Fig. 1A–E and Fig. 3A–F).^25,26^ We used the fixed, anatomically reviewed Cerebromap fluid-space model in MNI space to guide the labelling of each subject’s MRI-derived CSF based on proximity to the reference compartments (Fig. 1D and Fig. 3B,C,E,F). For each label, we calculated a three-dimensional signed Euclidean distance field in millimetres for each nonempty subject mask, with negative values inside and a half-voxel offset to place the interface between adjacent voxel centers (Supplementary Fig. 2A,B). We averaged the fields voxel by voxel with equal weight per contributing subject, then selected the isovalue whose enclosed voxel count most closely matched the rounded mean of the input mask volumes (Supplementary Fig. 2B,C). We estimated each label independently from the full MRI-derived masks and extracted its surface with marching cubes, retaining disconnected components and checking that exported meshes were closed and manifold (Fig. 1A,B, Fig. 3A–C and Supplementary Fig. 2C).

We retained separate AssemblyNet masks for the left and right main lateral ventricular components and inferior horns, third ventricle and fourth ventricle, forming composite lateral ventricular surfaces from the union of the main and inferior components when needed (Fig. 3A,D,G). We rendered basal cisterns, the Sylvian fissures and frontoparietal convexity CSF from the corresponding independently averaged masks, and used the full convexity mask for intensity sampling (Fig. 3B,C,E,F,H,I).

### B-mode intensity sampling within anatomical compartments

We sampled the pooled normalized B-mode volume at voxels within each mean anatomical mask with coverage by at least one ultrasound acquisition (Fig. 1F and Fig. 3G–I). For the broad comparisons, we formed a binary union of the masks assigned to each group and counted each voxel once within that group (Fig. 1F). For the individual fluid-space comparisons, we used the separate ventricular, cisternal, Sylvian and convexity masks associated with the anatomical panels (Fig. 3A–I). We binned normalized intensities in increments of 0.02, divided each bin count by the number of voxels sampled by ultrasound in that group or compartment and summarized the resulting spatial distributions with their voxelwise medians (Fig. 1F and Fig. 3G–I).

### Estimation of probe position and orientation and acquisition field coverage

We estimated probe contact from the superficial end of the reconstructed acquisition field and estimated the inward axis from the normal of a plane fitted to the superficial field boundary, oriented toward the sampled volume (Fig. 2A,B and Fig. 4A,B). We transformed contacts and axes to MNI coordinates and normalized the axes to unit length (Fig. 2A,B). We grouped the reviewed acquisition views by the side of the probe position into frontal, perisylvian (temporal and insular–opercular), and perirolandic (sensorimotor and temporoparietal) families and used the 86 lateral acquisitions for view-specific analyses (Fig. 2A,B,D and Fig. 4A,B). For each view, we averaged the contact locations and normalized the arithmetic mean of the individual inward unit vectors for the displayed mean direction (Fig. 2A,B and Fig. 4A,B).

We calculated subject-level coverage as 100 times the volume of the intersection between the acquired ultrasound field and the subject’s anatomical mask, divided by the full mask volume (Fig. 2C,D). We used the entry-side mask for paired structures, split the ambient and cerebellopontine cistern masks at MNI x = 0 mm, and evaluated the quadrigeminal cistern as a single volume (Fig. 2C,D). We computed the median within each view among subjects with a nonempty landmark mask, including those with zero overlap (Fig. 2D).

For the corticospinal tract, arcuate fasciculus and inferior fronto-occipital fasciculus, we mapped shared ICBM152-space atlas streamlines distributed through DSI Studio’s data resources to each of three RESECT MRI volumes using the stored displacement field and affine, then applied the corresponding MRI-to-MNI affine to obtain three alternative mappings of the reference tracts onto the ReMIND MNI grid (Fig. 2C,D).^35,36^ At each placement, we sampled streamline segments at intervals of at most 0.25 mm, rasterized them on the 1 mm grid, applied a 1 mm dilation and 2 mm morphological closing, and filled enclosed holes to create volumes enclosing the reference tracts (Fig. 2C). We measured ultrasound field overlap with each mapped tract volume separately and report the range of the three view-specific medians (Fig. 2D).

### Selection of matched MRI and ultrasound sections

For the cohort comparisons, we drew contours from the same MRI-derived mean segmentation masks on matched MRI and B-mode slices and held the section, orientation and crop fixed within each comparison (Fig. 1C–E and Fig. 3D–F). For the regional comparisons, we selected representative sections through each view’s landmarks at x = −18 and +18 mm for frontal, y = −20 mm for perisylvian and y = −30 mm for perirolandic (Fig. 4C–E). We used the same landmark colors in three dimensions and on the corresponding two-dimensional sections, displayed contours on B-mode only where ultrasound data were available, and used a fixed B-mode display range of 0–0.6 for the six regional means (Fig. 4C–E).

### Virtual probe reslicing and three-dimensional visualization

We sampled the coronal y = −16, sagittal x = −25 and axial z = +49 mm MNI planes (Fig. 5B–D). We interpolated B-mode intensities within the region sampled by the ultrasound acquisitions and displayed the corresponding selected atlas surfaces in three dimensions (Fig. 5A1–A3). In the interactive implementation, changing the position and orientation of the virtual probe changes the sampling plane through the cohort mean. The resulting B-mode section is displayed at the corresponding position and orientation in the three-dimensional atlas. The two-dimensional anatomical contours and intersecting fluid-space and deep-nucleus surfaces are derived from the mean MRI segmentations in the same coordinate frame (Fig. 5A–D).

### Statistics and Reproducibility

Analyses were descriptive. Each retained subject contributed one ultrasound acquisition. Whole-cohort analyses used 89 subjects, and comparisons of the six left- and right-sided views used 86 subjects. The subject was the unit of analysis for anatomical coverage, summarized by the median within each view. Compartment intensity distributions describe voxels in the mean atlas. Between-subject intensity variability at each location was summarized using the sample standard deviation across acquisitions covering that location. Details of inclusion, image averaging and coverage calculations are given above.

## Author contributions

S.B. led conceptualization and study design, developed the analysis software, performed the formal analysis, created the visualizations and wrote the original draft. N.B.-S. contributed to conceptualization, study design, methodology, interpretation, visualization and manuscript development, and supervised the study. R.B. and M.Y.F. contributed to clinical and anatomical interpretation and manuscript revision. L.J.C.C. and G.T. reviewed and edited the manuscript.

## Competing interests

[Author confirmation of competing interests pending.]

## Data availability

The original ReMIND imaging dataset is available from The Cancer Imaging Archive (10.7937/3RAG-D070). The post-AssemblyNet release and numerical figure inputs are being staged for Zenodo under reserved DOI 10.5281/zenodo.24646253. The derived archive’s reviewer download link is pending. [Cerebral Echo Atlas](https://remind.cerebromap.me/) provides interactive access to the whole-cohort and side-pooled display volumes.

## Code availability

The current [figure-source snapshot](https://github.com/drsiyarb/brainultrasound/commit/345affd9f37e6ca16c07ebe9285d4b71dfd9ab2e) includes scripts for Figures 1, 2 and 4 and Supplementary Figures 1–3. The repository is private. Reviewer access and the complete reproduction package are pending.

## Notes

https://doi.org/10.7937/3RAG-D070

### Competing Interest Statement

The authors have declared no competing interest.

