## Supplementary information for "A standardized anatomical atlas of human brain ultrasound"

### Supplementary Figure 1. Calculation of the mean MRI and B-mode images

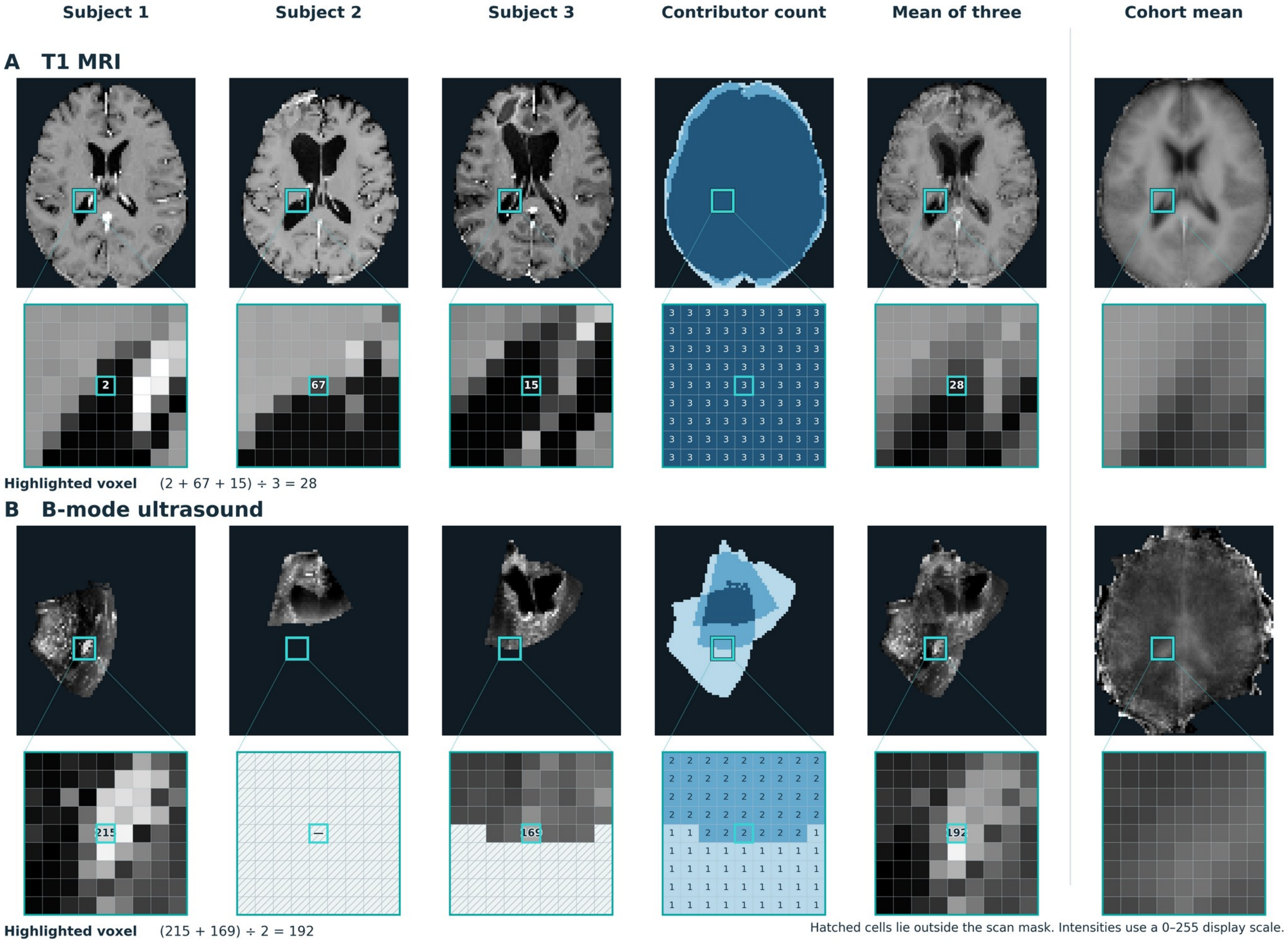



A, B. Voxelwise averaging of three registered T1-weighted MRI (A) and B-mode (B) images. The highlighted voxel lies within three MRI brain masks and two ultrasound acquisition fields. Hatching marks voxels outside the brain mask (A) or acquired field (B). The rightmost column shows the 89-subject means.

#### Supplementary Figure 2. Calculation of the mean ventricular segmentation

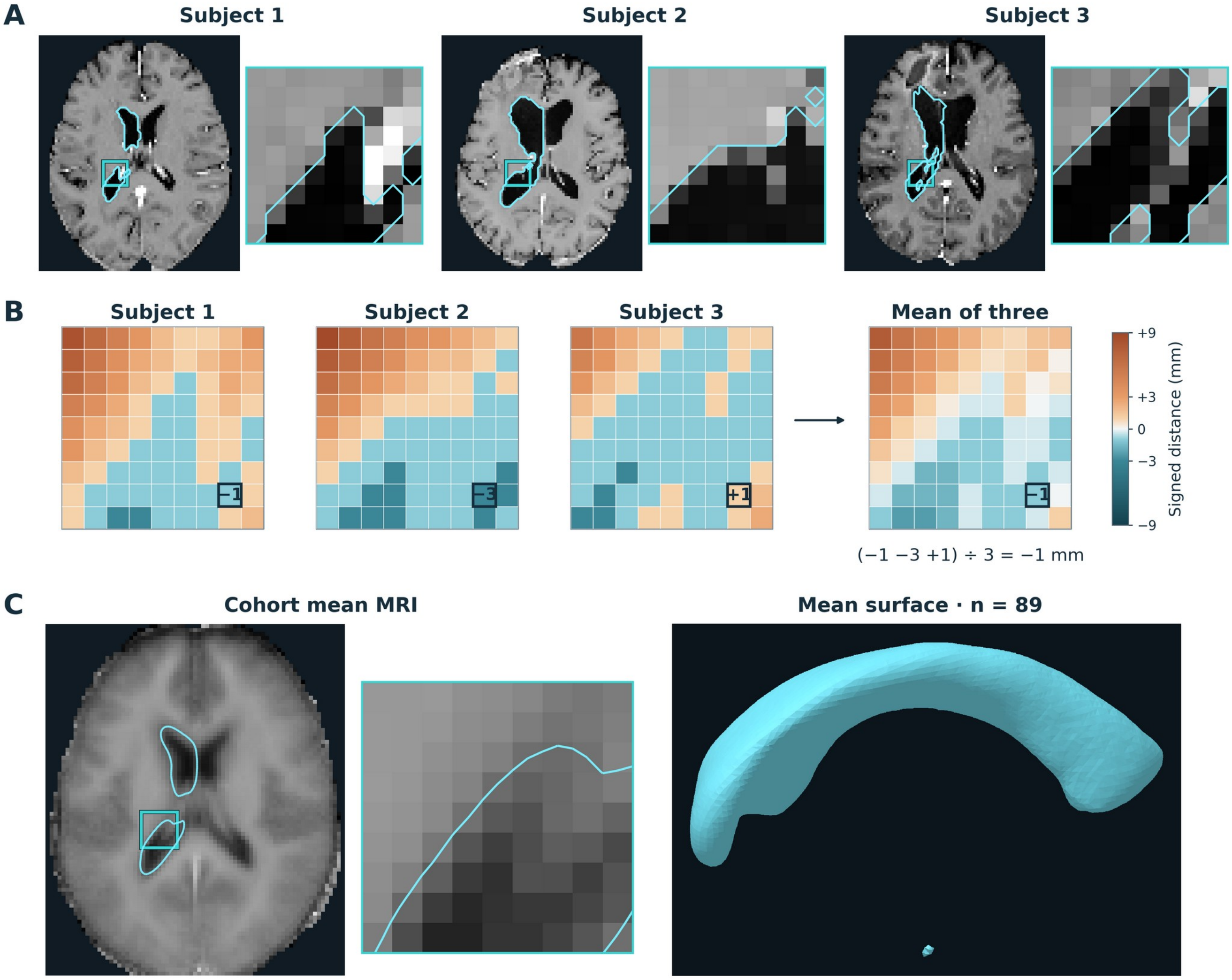


A. Individual left lateral ventricular masks. B. Signed boundary distances and their voxelwise mean. The highlighted voxel has a mean distance of −1 mm. C. The 89-subject mean surface and its outline on mean MRI.

### Supplementary Figure 3. Cohort quality control and excluded acquisitions

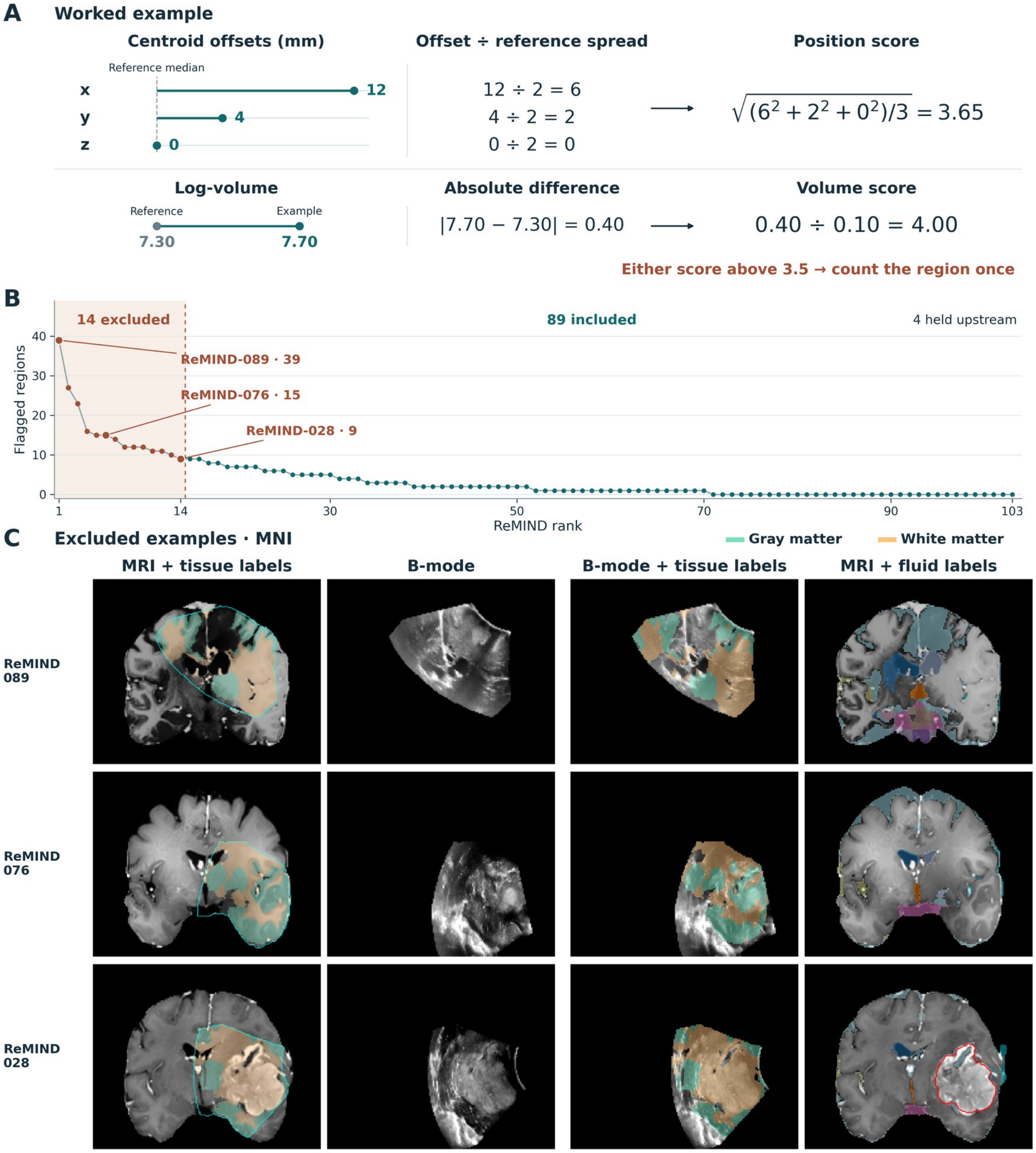


A. Worked position and log-volume scores for anatomical quality control. B. Ranking of 103 subjects by the number of flagged regions. Visual review excluded 14 and retained 89. Four additional subjects did not proceed beyond MRI segmentation. C. Coronal MRI and B-mode images show three tagged exclusions. Gray matter is mint, white matter is gold, and the ultrasound field is outlined in cyan.

#### Supplementary Figure 4. Spatial distribution of ultrasound sampling and intensity variability

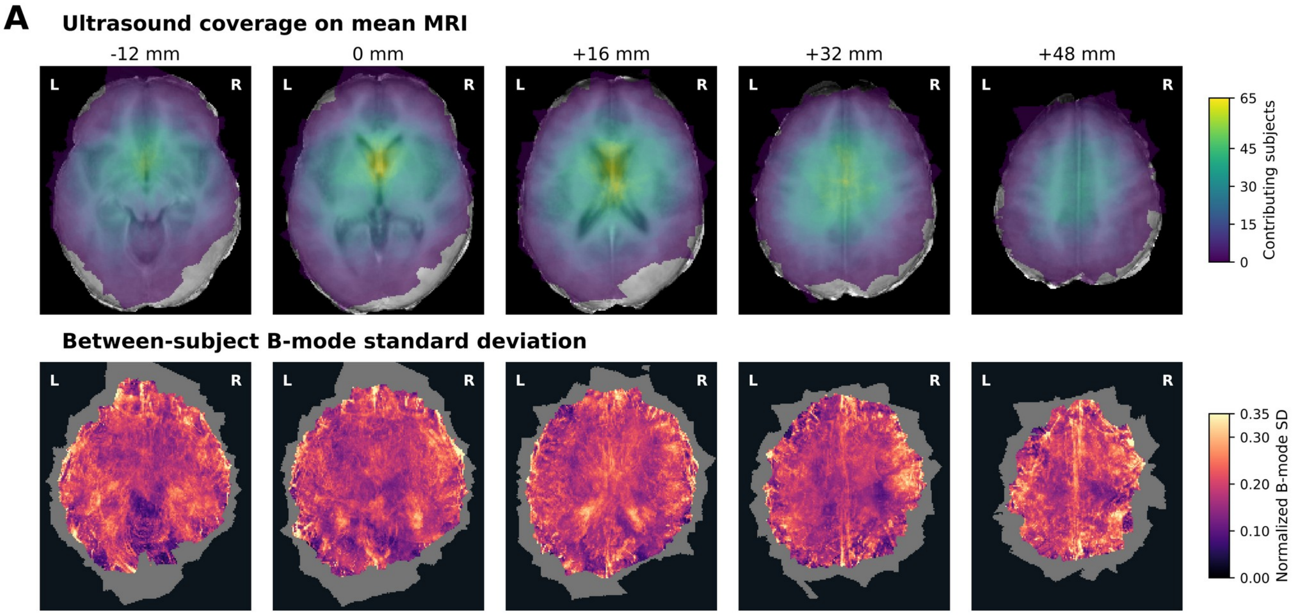


A. Number of ultrasound acquisitions covering each voxel, overlaid on mean MRI (top) and between-subject standard deviation of normalized B-mode intensity (bottom) at the same five axial levels. More acquisitions overlap near the centre of the combined field. Gray in the lower row marks voxels sampled by one to four acquisitions. B–D. Number of ultrasound acquisitions covering each voxel, overlaid on the corresponding mean MRI for left and right frontal (B), perisylvian (C), and perirolandic (D) views.

#### Supplementary Figure 4 continued (B–D)

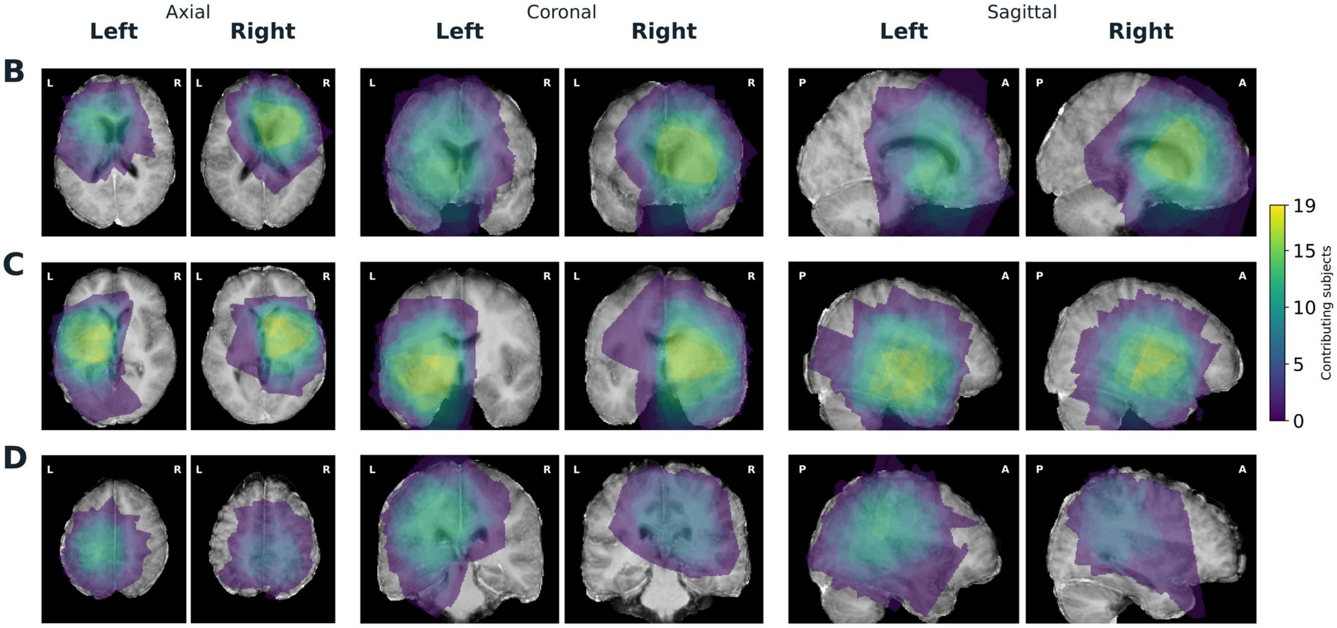
